# Genome-wide association study of compositional data: error rate control and pleiotropic variant detection

**DOI:** 10.64898/2026.12.15.773884

**Authors:** Clovis Pawula, Laure Sansonnet, Vincent Segura, Tristan Mary-Huard

## Abstract

Compositional traits are multivariate data with a constrained sample space representing the relative contributions of parts to a whole. Their genetic architecture is frequently investigated through genome-wide association studies (GWAS), e.g. for seed fatty acid profiles or biomass allocation. Although compositional data analysis (CoDA) relies on a well-established transform-then-model workflow accounting for this constraint, such traits are mostly analysed trait by trait on raw proportions. Neither the consequences of this practice nor the relevance of CoDA transformations combined with multi-trait approaches have been evaluated in a GWAS context. Using traits simulated from *Arabidopsis thaliana* and *Vitis vinifera* genotypes under various heritability levels and genetic architectures, we compared ten pipelines combining four data representations with single-trait, meta-analysis and multi-trait GWAS models. The union of single-trait GWAS systematically inflated the false discovery rate (FDR), regardless of the transformation applied. Combining a dimension-reducing transformation with meta-analysis or multi-trait models alleviated this inflation, although stringent multiple-testing correction was required to reach the nominal level. These pipelines also preferentially retained pleiotropic over part-specific variants. An optimal pipeline was identified and applied to *A. thaliana* seed fatty acid composition. It yielded non-inflated ***p***-values and fewer associations than the standard trait-by-trait approach, while uncovering new candidate regions. The recommended pipeline is readily available for further applications in plant and animal studies.

## 1 Introduction

Genome-wide association studies (GWAS) are routinely used to dissect the genetic architecture of quantitative traits. In many applications, these traits are compositional: they consist of several variables, each representing the relative contribution of one of the *D* parts to a whole (e.g. percentages, proportions; Filzmoser et al, 2018). For instance, in plant genetics, GWAS have been performed on seed fatty acid profiles (Branham et al, 2016; Leamy et al, 2017; Carlson et al, 2019), seed carbon/nitrogen/sulfur composition (Chen et al, 2021), organ ionomes (Yang et al, 2018), or even biomass allocation among organs (Golan et al, 2024). Although these traits are compositional, their specific properties are often overlooked in modelling. Compositional traits arise in two distinct ways. Data may be compositional *by design*, when the measurement are directly expressed relatively to a whole (e.g. a chromatographic fatty acid profile that quantifies each compound as a proportion of total lipids). Alternatively, data may be compositional *by choice*, when absolute measurement are available but are consciously represented as proportions of a whole (e.g. expressing organ dry masses as proportion of whole-plant biomass in order to focus on allocation rather than on size). In both cases, the analysed traits carry only relative information and share the same statistical properties.

Compositional data do not lie in the usual Euclidean space ℝ^*D*^ but in the (*D−* 1)-dimensional simplex (Aitchison, 1986; Filzmoser et al, 2018). Proportions or percentages, which sum to a constant, are the most common representation of such data, although compositional data do not necessarily sum to a constant when observed (Filzmoser et al, 2018). Because of this constrained sample space, correlations computed between parts are spurious: they depend on the set of parts considered and are biased towards negative values, since an increase in one part mechanically decreases the others. The variance–covariance matrix of constant-sum constrained compositions is also singular, which prevents the use of standard multi-trait models. More generally, distances, means and variances computed directly on the parts are not interpretable in the usual way (Aitchison, 1986; Van den Boogaart and Tolosana-Delgado, 2013; Filzmoser et al, 2018). To address these issues, compositional data analysis (CoDA) follows a transform-then-model workflow: the composition is first mapped onto a coordinate system in which classical multivariate methods are valid, and the model of interest is then fitted to these coordinates (Aitchison, 1986; Van den Boogaart and Tolosana-Delgado, 2013; Filzmoser et al, 2018). Several families of transformations are available, differing in whether they merely remove the constant-sum constraint or additionally reduce the dimension of the dataset to *D −* 1 coordinates, and in their ability to handle zero values (Wang et al, 2007; Filzmoser et al, 2018; Alenazi, 2023).

To the best of our knowledge, the CoDA transform-then-model workflow has rarely, if ever, been applied in GWAS. Compositional traits are most often analysed trait by trait, on raw or marginally transformed proportions (e.g. Branham et al, 2016; Leamy et al, 2017; Chen et al, 2021). Such a workflow simultaneously ignores the constrained space of the data and the covariance between the parts of the composition, yet its implications have never been evaluated in a GWAS context. A few authors do mention these particular properties explicitly (Carlson et al, 2019) and leverage the between-part covariance through multi-trait approaches, but without applying any compositional transformation beforehand. Multi-trait approaches, such as multi-trait or meta-analysis models (Korte et al, 2012; De Walsche et al, 2025), may indeed be of interest for the GWAS of compositional traits, but they remain to be evaluated within a transform-then-model workflow, namely when applied after a compositional data transformation. Such an evaluation is all the more relevant as multivariate models are expected to improve the detection of pleiotropic variants (i.e. variants having an effect on more than one part), a property already reported in other contexts (Korte et al, 2012; Stephens, 2013) but never assessed for compositional traits, for which shared biosynthetic pathways make pleiotropy particularly likely.

In this study, we investigated how the transform-then-model workflow impacts the performance of GWAS for compositional traits. Using contrasting genotypic datasets from *Arabidopsis thaliana* (Horton et al, 2012) and *Vitis vinifera* (Flutre et al, 2022), we simulated compositional traits across various heritability levels and genetic architectures, including pleiotropy. This allowed us to thoroughly compare different combinations of compositional data transformation (i.e. raw proportions and transformed traits) with GWAS models (i.e. single-trait, meta-analysis or multi-trait) to provide clear guidelines for analyzing compositional data. Specifically, we first evaluate the limitations of the classical approach (single-trait models on raw proportions). We then show how properly configured multi-trait approaches, applied to appropriately transformed data, improve error rate control and QTN detection, with a particular focus on pleiotropic effects. Finally, we validate the best-performing pipeline on a real dataset of *Arabidopsis thaliana* seed fatty acids (Branham et al, 2016), contrasting our findings with the standard trait-by-trait approach to demonstrate its biological relevance.

## 2 Materials and Methods

This study followed a two-step approach. We first simulated compositional traits using real genotypic data to assess different analysis pipelines that integrate compositional data transformations with GWAS models. Based on the simulation results, we then identified the optimal pipeline and applied it on a real compositional dataset from the literature to benchmark our results against existing findings.

### 2.1 Simulations

#### 2.1.1 Genotype datasets

We used two real genotypic datasets as a basis for simulations. The first dataset came from *A. thaliana*. It consisted in 214,051 SNPs for 1,307 accessions belonging to the RegMap panel (Horton et al, 2012). The second dataset comes from *V. vinifera*. It included 277 individuals representative of the grapevine cultivated diversity, genotyped for 82,868 SNPs obtained by merging microarray and genotype-by-sequencing data (Flutre et al, 2022), of which 81,287 were retained after removal of non-physically mapped SNPs.

#### 2.1.2 Generative model

A five-part composition generative model was used for both genotypic datasets. The model consisted of three steps: (1) the generation of genetic values, (2) their conversion into expected proportions, and (3) the generation of compositional phenotypes. Genetic values were generated for each part using an additive model with 10 major Quantitative Trait Nucleotides (QTNs) and a polygenic background of 1,000 low-effect QTNs. Major QTNs were randomly sampled from 14 out of the 19 chromosomes and from 4 out of the 5 chromosomes of the *V. vinifera* and *A. thaliana* genomes, respectively. These major QTN-free chromosomes, hereafter referred to as *H*_0_ chromosomes, were used to calculate the False Positive Rate (FPR), see hereafter. Each genetic value was defined as the sum of its major and background-effect contributions, normalized so that the major QTNs accounted for 80% of the total genetic variance and the polygenic background for 20%, as shown by

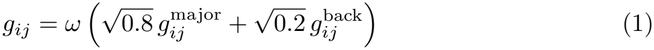

with *g*_*ij*_ the genetic value of individual *i* for part 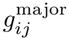 the standardised sum of 10 major QTN allelic effects of individual *i* for part 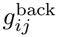 the standardised sum of the 1,000 polygenic background QTN allelic effects of individual *i* for part *j*. Major QTN effects were randomly drawn from 𝒩(0, 0.1) while background QTN effects were sampled uniformly from {+1, −1}. The parameter *ω* = 0.6 is a scaling factor applied to prevent compositions with excessive inter-part variance, determined empirically.

Genetic values were then converted for each individual to expected proportions using the following softmax function:

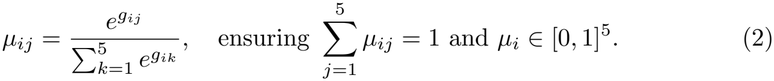

Phenotype proportions were randomly generated from a Dirichlet distribution using the expected proportion vectors as follows:

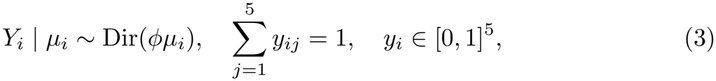

with *Y*_*i*_ the random vector of phenotypic proportions for individual *i*. Here *µ*_*i*_ and *ϕ* respectively correspond to the expected proportion vector and the precision parameter controlling the variance around these expectations, i.e. 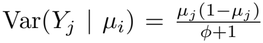 (Douma and Weedon, 2019). Higher values of *ϕ* result in compositions closer to their expected values, corresponding to higher broad-sense heritability. Since marginal variances depend on *µ*_*j*_, they differ between parts, causing broad-sense heritability to vary between parts for a given *ϕ*.

#### 2.1.3 Simulation settings

The phenotypic data were simulated to assess the performance of the analysis pipelines under various settings differing in sample size, broad-sense heritability, and genetic architecture. Three different samples were used to evaluate the sample size effects, two were random subsamples of the *A. thaliana* dataset, of 554 and 831 individuals and one was the *V. vinifera* sample (277 individuals). A range of broad-sense heritabilities was also evaluated using three values of *ϕ*: 20, 60 and 100. Moreover, since pleiotropy is expected to occur in some compositional datasets, we simulated two genetic architectures. In the first one, all QTNs were part-specific. In the second one, two pairs of parts were selected to share half (i.e., 5) of their QTNs. For the first pair, the effects associated with the shared QTNs were identical, whereas for the second pair they were opposite. All other QTNs were part-specific. The genetic background process remained unchanged. All combinations of the three genotypic samples, three heritability levels, and two genetic architectures were simulated, resulting in 18 settings (Supplementary table 1). For each setting, 50 simulated datasets were independently generated.

**Table 1.**
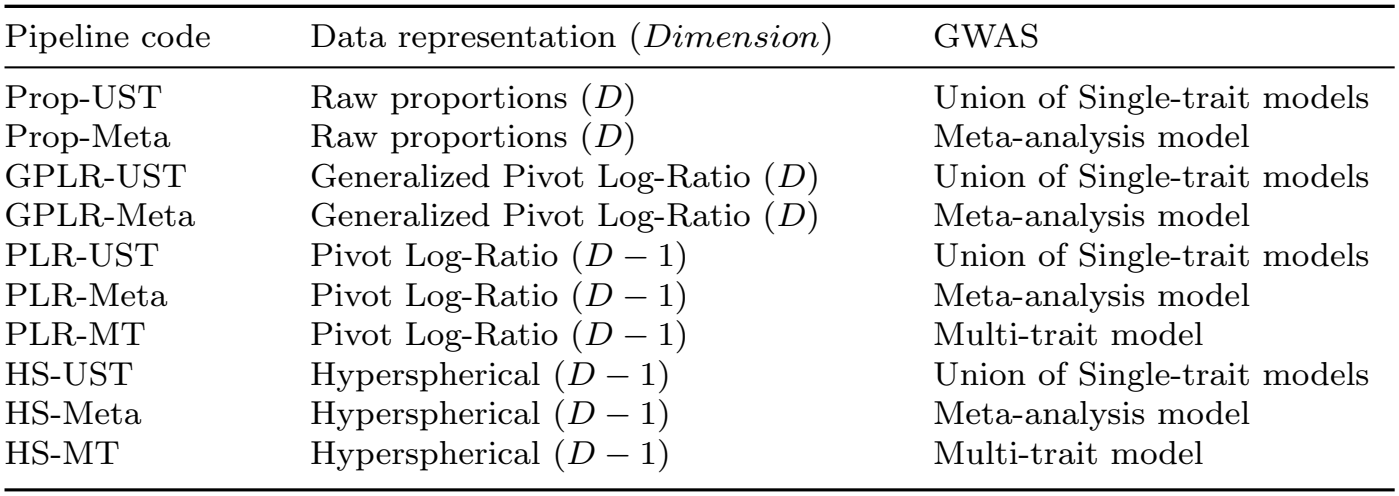
Evaluated pipelines for performing GWAS on compositional data.

#### 2.1.4 Data analysis

We followed the transform-then-model workflow (Aitchison, 1986; Van den Boogaart and Tolosana-Delgado, 2013; Filzmoser et al, 2018), which accounts for the specific properties of compositional data while enabling the use of existing GWAS models, to perform the analyses. Such an approach yielded 10 pipelines, corresponding to applicable combinations of 4 data representations and 3 GWAS models (Table 1).

##### Compositional data transformation

The four evaluated data representations were: the non-transformation approach by analyzing the raw simulated proportions of the *D*-parts (*D* = 5), the Generalized Pivot Log-Ratio (GPLR, Eq. (4)), the Pivot Log-Ratio (PLR, Eq. (5)), and the hyperspherical transformation (HS, Eq. (6)), each mapping the data to a different coordinate system (Wang et al, 2007; Filzmoser et al, 2018; Alenazi, 2023).

The GPLR transformation (Filzmoser et al, 2018) is defined as:

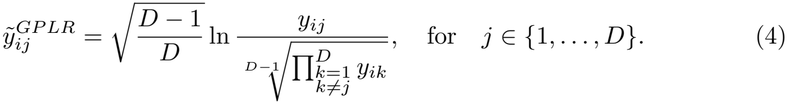

The GPLR removes the unit-sum constraint but introduces a zero-sum constraint and thus maintains the singularity of the variance-covariance matrix observed for raw proportions, a limitation removed by the PLR transformation.

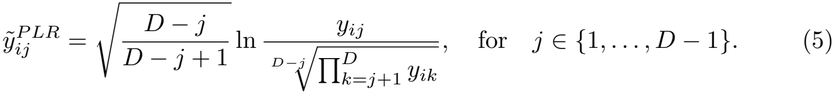

The PLR expresses the data in an orthonormal Euclidean space of *D −* 1 dimensions, removing the sum constraint and making the variance-covariance matrix of the dimensionally reduced data invertible (Filzmoser et al, 2018). However, as with all other log-ratio-based transformations, the PLR does not support the presence of zeros whereas the HS transformation does (Wang et al, 2007).

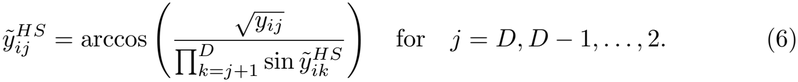

The HS transformation converts the *D* correlated parts into *D−* 1 angles free of any sum constraint, by mapping square-rooted proportions from a Cartesian coordinate system onto a hyperspherical coordinate system. The HS transformation is computed using a backward recursive algorithm (Wang et al, 2007), starting from *j* = *D* and progressing to *j* = 2.

##### GWAS models

Among the three types of GWAS evaluated, single-trait models and meta-analysis were applied to all compositional data representations (Table 1). Multi-trait GWAS models, however, were only applied to PLR and HS transformed data, as singularity of the variance-covariance matrix hindered their use with raw proportions and GPLR-transformed data (Table 1).

Single-trait analyses consisted of fitting, single-trait and SNP-by-SNP, linear mixed models using the R package MM4LMM (Laporte et al, 2022):

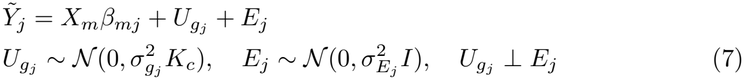

with 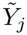 the vector of phenotypes for the variable *j*, either raw or transformed proportions, *X*_*m*_ the vector of allelic states at the marker *m*, coded as 0, 1, or 2, *β*_*mj*_ the effect size of that marker, 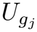 the vector of genetic background random effects for the variable *j*, and *E*_*j*_ the errors. The covariance structure of the genetic background random effects is given by *K*_*c*_, the genotype relationship matrix calculated for chromosome *c* under the Leave-One-Chromosome-Out procedure (Yang et al, 2014) using the method of Astle and Balding (2009), implemented in the R package statgenGWAS (van Rossum and Kruijer, 2026). The null hypothesis *H*_0_: *β*_*mj*_ = 0 was tested by type III tests. A SNP was considered significantly associated with the composition if it reached significance in at least one of the *D* or *D −* 1 single-trait models. This approach is hereafter referred to as the union of single-trait GWAS. Bonferroni and Benjamini-Hochberg (BH) corrections were considered to account for multiple testing and applied trait by trait.

As a first multi-trait approach, we used the random-effect meta-analysis model implemented in the R package metaGE (De Walsche et al, 2025). For each marker *m* and compositional variable *j*, a z-score was computed from the single-trait GWAS *p*-values as *Z*_*mj*_ = *−* Φ^*−*1^(0.5 *p*_*mj*_) *×* sign(*β*_*mj*_), and the vector *Z*_*m*_ gathering the z-scores of marker *m* across all compositional variables was modeled as:

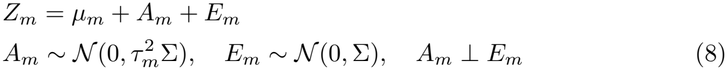

with *µ*_*m*_ the fixed effect of the marker common to all compositional variables, and 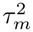 the variance of the random marker effect, allowing the effect to vary across variables. Σ is the between-variable correlation matrix, estimated from markers with *p >* 0.6 (i.e., markers likely under *H*_0_) as proposed in De Walsche et al (2025). The null hypothesis *H*_0_: *µ*_*m*_ = 0 and [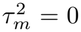 was tested against *H*_1_: *µ*_*m*_*≠*0 or 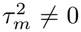 using a likelihood ratio test.

Alternatively, we considered the multi-trait model of Korte et al (2012). Specifically, for each marker *m*, the association was evaluated using the following model:

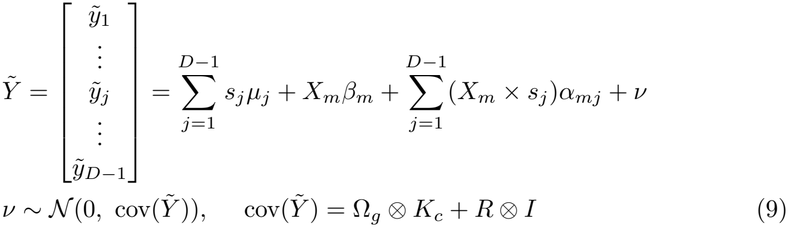

with 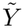 the stacked vector of compositional variables, *s*_*j*_ an incidence vector indicating values belonging to compositional variable *j* by a 1 and 0 otherwise, and *µ*_*j*_ the intercept of the *j*^th^ variable. *β*_*m*_ is the effect of the marker *m* that is common to all variables, while the term *α*_*mj*_ is a variable-specific effect. The random term 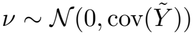 simultaneously represents genetic and error effects. The covariance matrix of 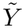 was not estimated for each marker but rather only once for all markers of the same chromosome *c* in accordance with the Leave-One-Chromosome-Out procedure (Yang et al, 2014) to reduce computational burden. For each chromosome *c*, the (*D −* 1) *×* (*D −* 1) genetic and error covariance matrices Ω_*g*_ and *R* were estimated through reproducing kernel Hilbert space regression with a factor analytic covariance structure (Pérez-Rodríguez and de los Campos, 2022) fitted to:

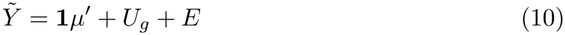

with 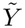 the matrix of compositional variables, 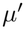 a vector of variable-specific intercepts, *U*_*g*_ the matrix of random genetic effects, and *E* the matrix of residuals. F-tests were performed to evaluate *H*_0_: *β*_*m*_ = 0 and all *α*_*mj*_ = 0 against *H*_1_: *β*_*m*_*≠*0 or at least one *α*_*mj*_ *≠*0.

#### 2.1.5 Performance evaluation

The different pipelines were compared based on their error rates and power. Regardless of the threshold, a significant SNP was considered a true positive (TP) if it was within a window of 250 kb (for *A. thaliana*) or 1.5 Mb (for *V. vinifera*) around a major QTN, otherwise, it was considered a false positive (FP). These window sizes were deliberately chosen to be large, in order to minimize the number of non-causal SNPs in linkage disequilibrium (LD) with a major QTN that could be detected outside the window at high heritability, and thus misclassified as FP. A causal region was considered detected if at least one significant SNP fell within the corresponding window. FDR was calculated as 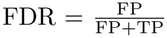, while power was defined as the proportion of detected causal regions out of the total number of causal regions across all compositional parts. Power and FDR were computed across a range of significance thresholds to draw Power *vs*. FDR curves. Additionally, for each setting and analysis pipeline, we computed the FPR as the proportion of replicates (out of 50) in which *H*_0_ chromosomes contained at least one significant SNP. Performance metrics were also computed after applying Bonferroni and BH corrections at *α* = 0.05. Finally, to specifically evaluate how the pipeline affects GWAS performance depending on the type of QTNs, power was also computed separately for pleiotropic and marginal QTNs within scenarios including pleiotropy.

### 2.2 Real data analysis

#### 2.2.1 Phenotypic dataset

The PLR-Meta pipeline described in Table 1 was applied to a biological dataset. This dataset included the proportions of nine seed fatty acids measured by gas chromatography on 391 *A. thaliana* accessions (Branham et al, 2016). Briefly, each accession was represented by three plants grown in pots in a glasshouse. For each replicate, the fatty acid extraction of 30 randomly chosen seeds was duplicated, and the results were averaged on a per-plant basis. The associated genotypic dataset used in Branham et al (2016) was a subsample of the RegMap panel extracted from Horton et al (2012).

#### 2.2.2 GWAS models and post GWAS analyses

GWAS were performed using the PLR-Meta pipeline and compared with the common union of single-trait GWAS approach applied by Branham et al (2016) on biological data. First, the PLR transformation was applied to a per-plant basis, reducing the dimension of the dataset from 9 to 8 variables. Then, single-trait GWAS models were fitted using MM4LMM (Laporte et al, 2022) as described in Eq. 7, with the addition of an incidence matrix *Z* of dimension *N*_plants_ *× N*_accessions_ to account for repeated measurements per accession. Finally, the meta-analysis model of Eq. 8 was fitted using the metaGE R package (De Walsche et al, 2025) and p-values were corrected using BH correction at *α* = 0.1. This multiple-testing correction was selected to ease comparisons with the results of Branham et al (2016).

For comparison, we applied a workflow comparable to that of Branham et al (2016). In the initial study, raw fatty acid proportions were Box-Cox transformed, single-trait models of Eq. 7 were fitted, and significant SNPs were defined by applying a marginal BH correction at *α* = 0.1 followed by the union strategy. This analysis was replicated using MM4LMM for GWAS detection.

To compare the genomic regions detected by both pipelines, windows of 10 kb upstream and downstream were defined around each significant SNP, as in Branham et al (2016). Two SNPs were considered to belong to the same genomic region if their windows overlapped. For each region detected by only one of the two pipelines, the effect of the top SNP was investigated by plotting the distribution of the genetic values as a function of genotypes. Its global effect on fatty acid composition was assessed by performing a PCA on the standardized genetic values of the nine fatty acids and by comparing genotype centroids. For this comparison only, genetic values were estimated one trait at a time on the untransformed proportions, using single-trait linear mixed models accounting for kinship.

## 3 Results

### 3.1 Simulations

The different pipelines combining compositional data transformation and GWAS model were applied to simulated datasets to assess their performances. As simulation settings may influence these performances, we first investigated the effect of the simulation parameters *ϕ* and *ω* on the distribution of raw proportions to generate datasets similar to those encountered in the literature (Branham et al, 2016; Leamy et al, 2017).

Figure 1 displays a summary of six datasets generated from the *A. thaliana* (*N* = 831) genotypic data with *ϕ* ∈ {20, 60, 100} and *ω* ∈ { 0.6, 1}. Parameter *ω* is related to the shape of the proportion distributions: higher values of *ω* reduce the variance of minor parts while increasing the variance of major parts, mechanically inflating inter-part variance. We therefore fixed *ω* = 0.6 to generate compositions with fairly balanced component values, avoiding extreme marginal variances cases as observed at *ω*=1 (Fig. 1). At a given *ω*, increasing *ϕ* reduced the variance of all components, affecting only residual variance and thus increasing compositional heritability. The realized heritabilities ranged on average from 0.51 (*ϕ* = 20) to 0.82 (*ϕ* = 100) for datasets generated from *A. thaliana*, and from 0.36 (*ϕ* = 20) to 0.71 (*ϕ* = 100) for those generated from *V. vinifera* (Supplementary Figure 1). These settings encompassed a broad range of heritability levels, consistent with those reported for real compositional datasets (Branham et al, 2016; Leamy et al, 2017; Carlson et al, 2019).

**Fig. 1.**
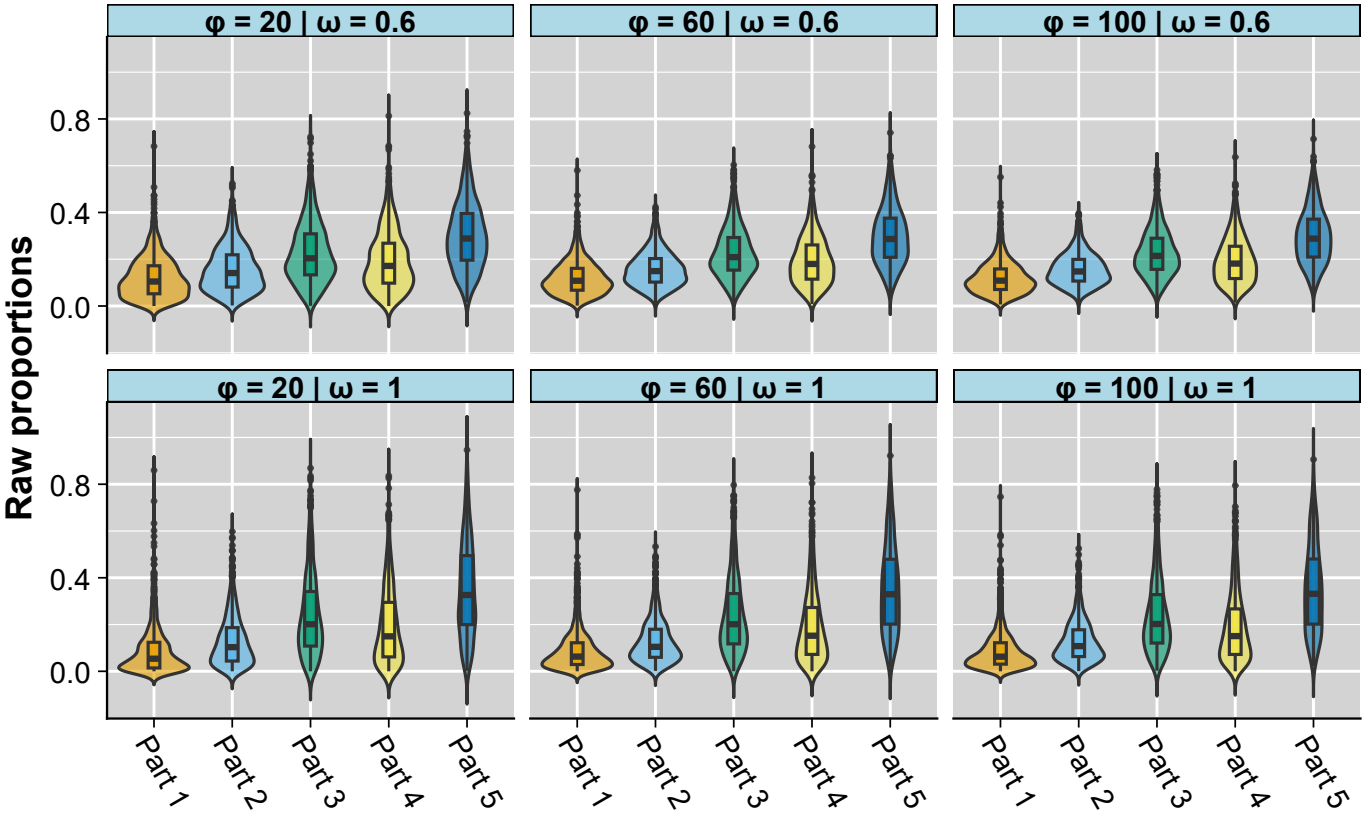
Effect of the *ϕ* and *ω* values on simulated raw proportion distributions. Proportions were simulated based on the *A. thaliana* (*N* = 831) dataset without pleiotropic QTNs

#### 3.1.1 Single-trait GWAS

Each simulated dataset was analysed using 4 different data representations: raw proportions, GPLR, PLR, or HS, and the genetic architecture of simulated compositions was subsequently investigated using single-trait GWAS models (Table 1). Figure 2 compares the power/FDR ratio between the four compositional data transformations in combination with single-trait GWAS models for the *A. thaliana* (*N* = 831) dataset and the two simulated genetic architectures. All power/FDR curves overlapped, indicating that the power/FDR ratio was very similar between the transformations, being slightly higher for raw proportions and GPLR. This trend was consistent regardless of the simulated genetic architecture. In addition, power/FDR ratio was higher for datasets simulated with high heritability (*i*.*e*. high *ϕ* value) as the power was higher at constant realized FDR.

**Fig. 2.**
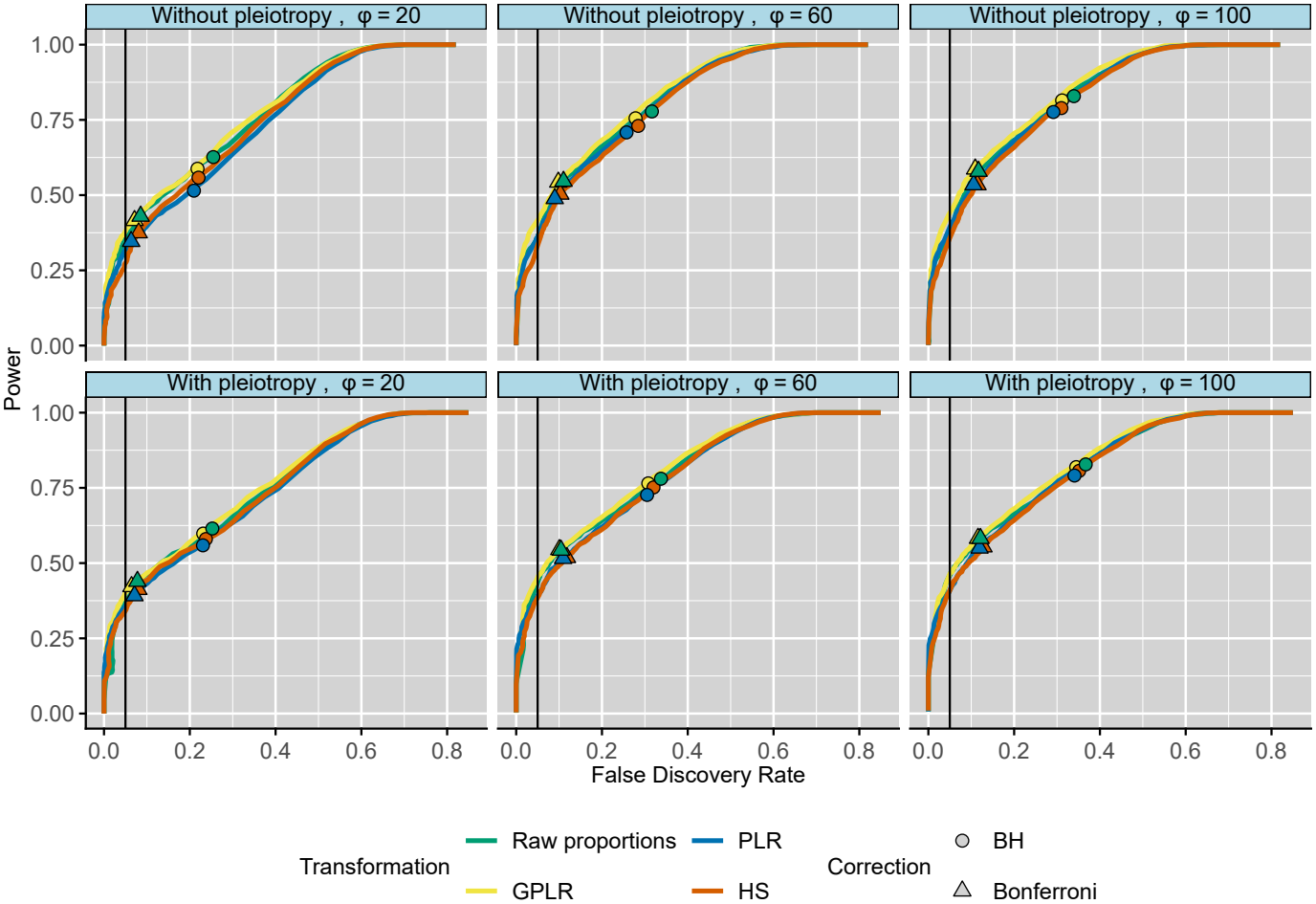
Power versus FDR curves of four compositional data transformations combined with single-trait GWAS models. Triangles and points indicate the power and FDR obtained after Bonferroni and BH corrections (*α* = 0.05), respectively. For both genetic architectures and each heritability level, power and FDR were averaged over 50 replicates. The data were simulated based on the *A. thaliana* dataset including 831 individuals.

After multiple testing corrections, namely, Bonferroni (Fig. 2, triangles) and BH (Fig. 2, points), all transformations failed to control the FDR at the requested nominal level of 5%. The FDR values were heavily inflated with the BH correction (ranging between 0.212 and 0.370), while they were slightly lower with the Bonferroni correction^1^. Yet, they ranged between 0.064 and 0.130 and thus were still above the common target 0.05. The FDR increased as heritability increased, regardless of the correction method used. For example, for datasets simulated without pleiotropy, the average FDR ranged from 0.076 (at *ϕ* = 20) to 0.112 (at *ϕ* = 100). Similar trends were observed when examining the Power *vs*. FDR curves for compositional traits simulated based on the *V. vinifera* dataset and the alternative *A. thaliana* dataset (*N* = 554; Supplementary Figures 2 and 3). This heritability dependent increase was also founded for the FPR in some settings (Supplementary Figures 4).

**Fig. 3.**
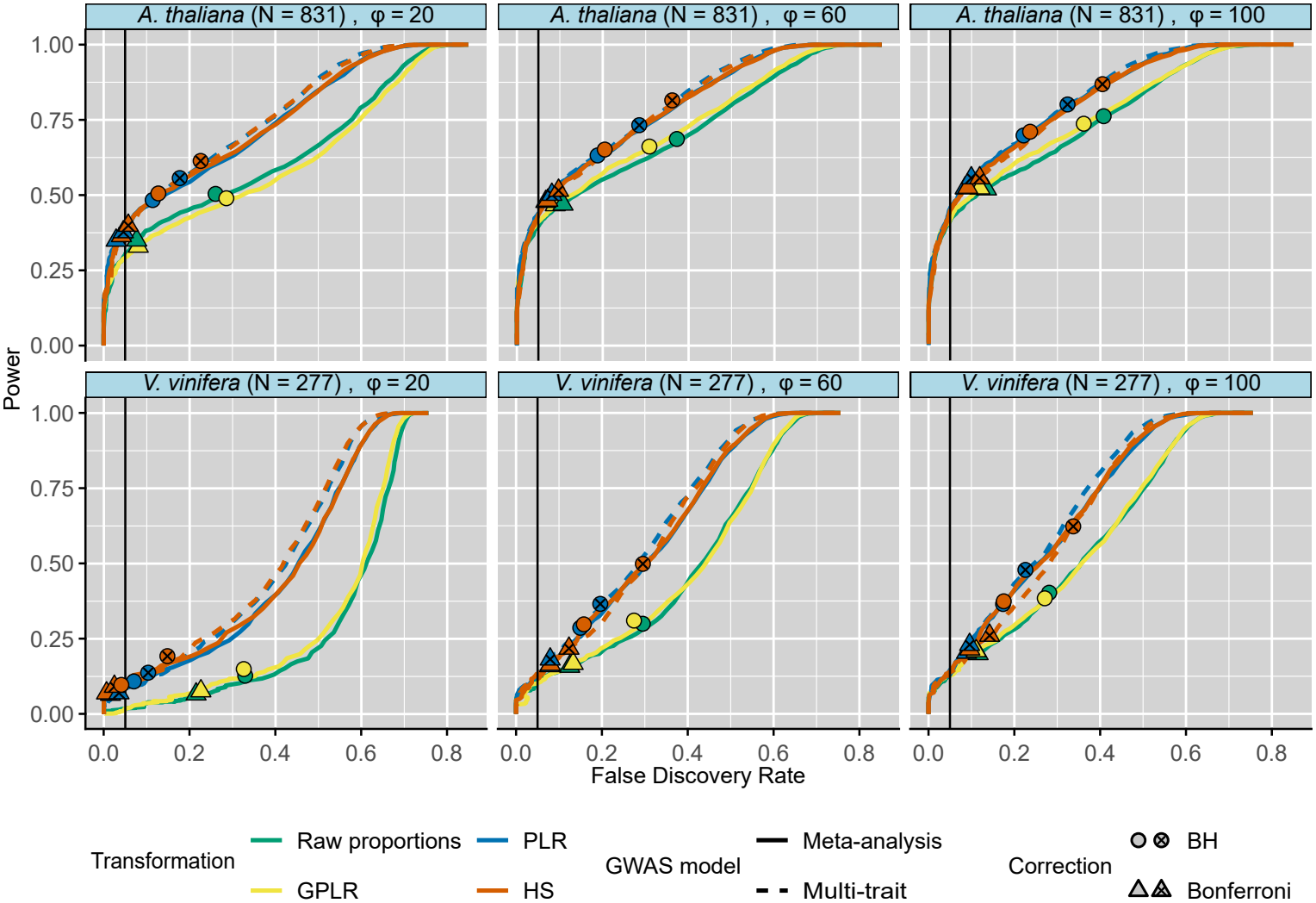
Power versus FDR curves of four compositional data transformations combined with meta-analysis or multi-trait GWAS models. Triangles and circles indicate, respectively, the power and FDR obtained after Bonferroni and BH corrections (*α* = 0.05). Crossed symbols correspond to multi-trait GWAS, plain symbols to meta-analysis. The compositional data were simulated to include pleiotropic QTNs in their genetic architecture, based on the *A. thaliana* (*N* = 831) dataset (top row) and on the *V. vinifera* (*N* = 277) dataset (bottom row). For each genotypic dataset and heritability level, power and FDR were averaged over 50 replicates.

**Fig. 4.**
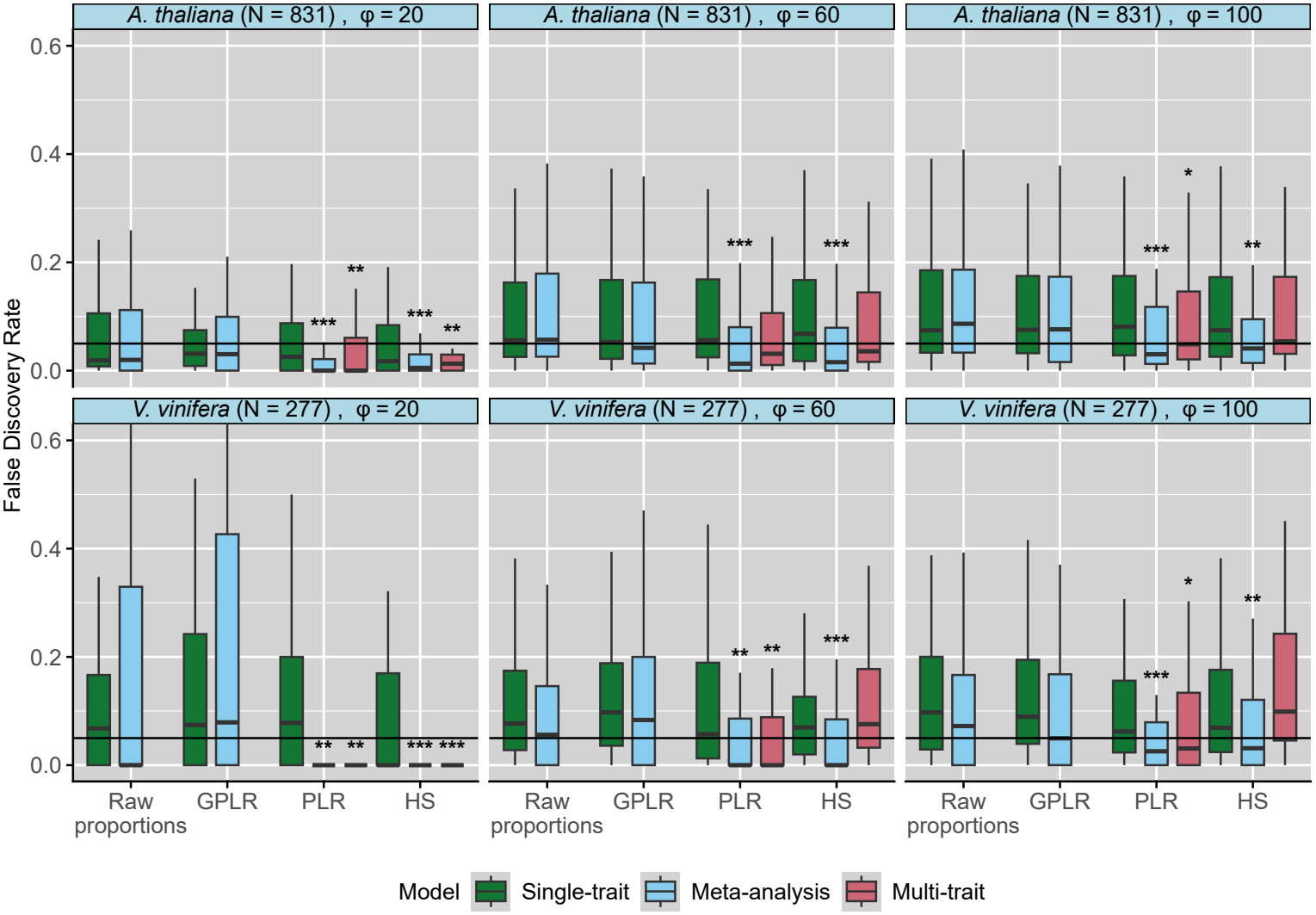
Boxplots of FDR at bonferroni threshold of four compositional data transformations combined with three different GWAS models. The data were simulated under the pleiotropic architecture with both the *A. thaliana* (*N* = 831, top row) and on the *V. vinifera* (*N* = 277, bottom row) datasets. The FDR distribution of each pipeline was compared to the FDR distribution of the Prop-UST pipeline using a paired Wilcoxon signed-rank test and Bonferroni correction (*: *p <* 0.05; **: *p <* 0.01; ***: *p <* 0.001).

#### 3.1.2 Dimension reduction and multi-trait approaches maintain low FDR

When investigating the genetic architecture of multivariate data with between-trait covariance, a natural approach is to exploit this covariance by applying meta-analyses or multi-trait models. We therefore evaluated the performance of the different transformations in combination with these approaches, where applicable. Using raw proportions or GPLR in combination with meta-analysis (multi-trait models could not be applied due to singular variance–covariance matrices) resulted in low power and FDR inflation (Fig. 3). At constant power, the PLR and HS transformations often showed reduced FDR in comparison with raw proportion or GPLR for both GWAS models (*i*.*e*., multi-trait and meta-analysis; Fig. 3). Still, BH correction at *α* = 0.05 failed to yield a FDR at the targeted level whatever the pipeline (Fig. 3), although this inflation was less important when using the PLR-Meta and the HS-Meta pipelines. These observations were consistent across genotypic datasets and genetic architectures (Fig. 3; Supplementary Figures 5 and 6). However, two major differences were observed. First, power was lower for the *V. vinifera* dataset, due to its smaller sample size. Second, FDR inflation induced by the use of raw proportions and GPLR appeared even more pronounced in datasets with low expected power with both a reduced sample size and a low heritability (Fig. 3, *V. vinifera* at *ϕ* = 20).

**Fig. 5.**
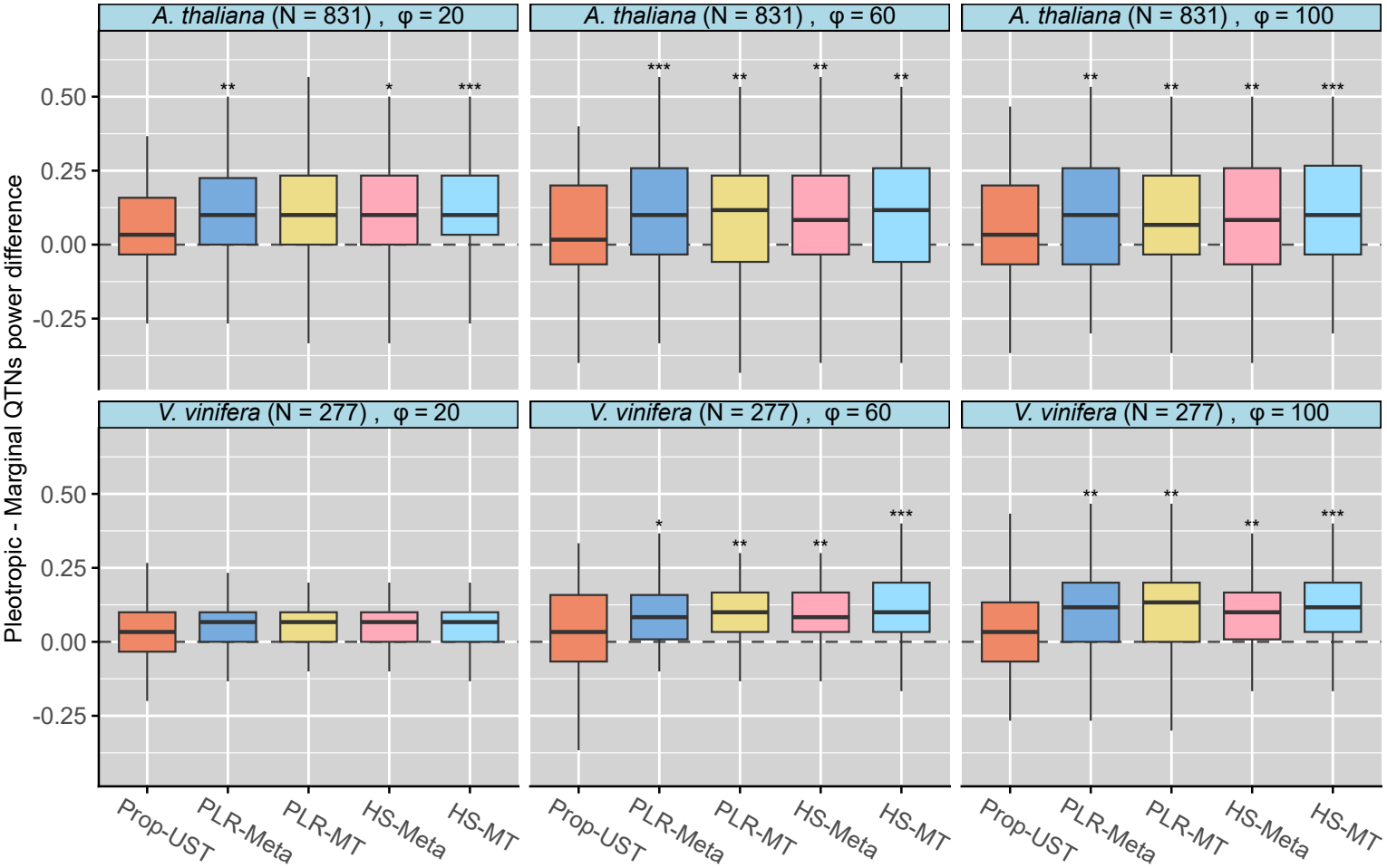
Boxplot of marginal and pleiotropic QTNs power differences at bonferroni threshold for five pipelines. Compositional data were simulated under the pleiotropic architecture with both the *A. thaliana* (*N* = 831, top row) and the *V. vinifera* (*N* = 277, bottom row) datasets. The distribution of marginal and pleiotropic QTNs power differences of each pipeline was compared to that of the Prop-UST pipeline on the same replicate using a paired Wilcoxon signed-rank test, Bonferroni-corrected for the four comparisons shown within each panel (*: *p <* 0.05; **: *p <* 0.01; ***: *p <* 0.001).

**Fig. 6.**
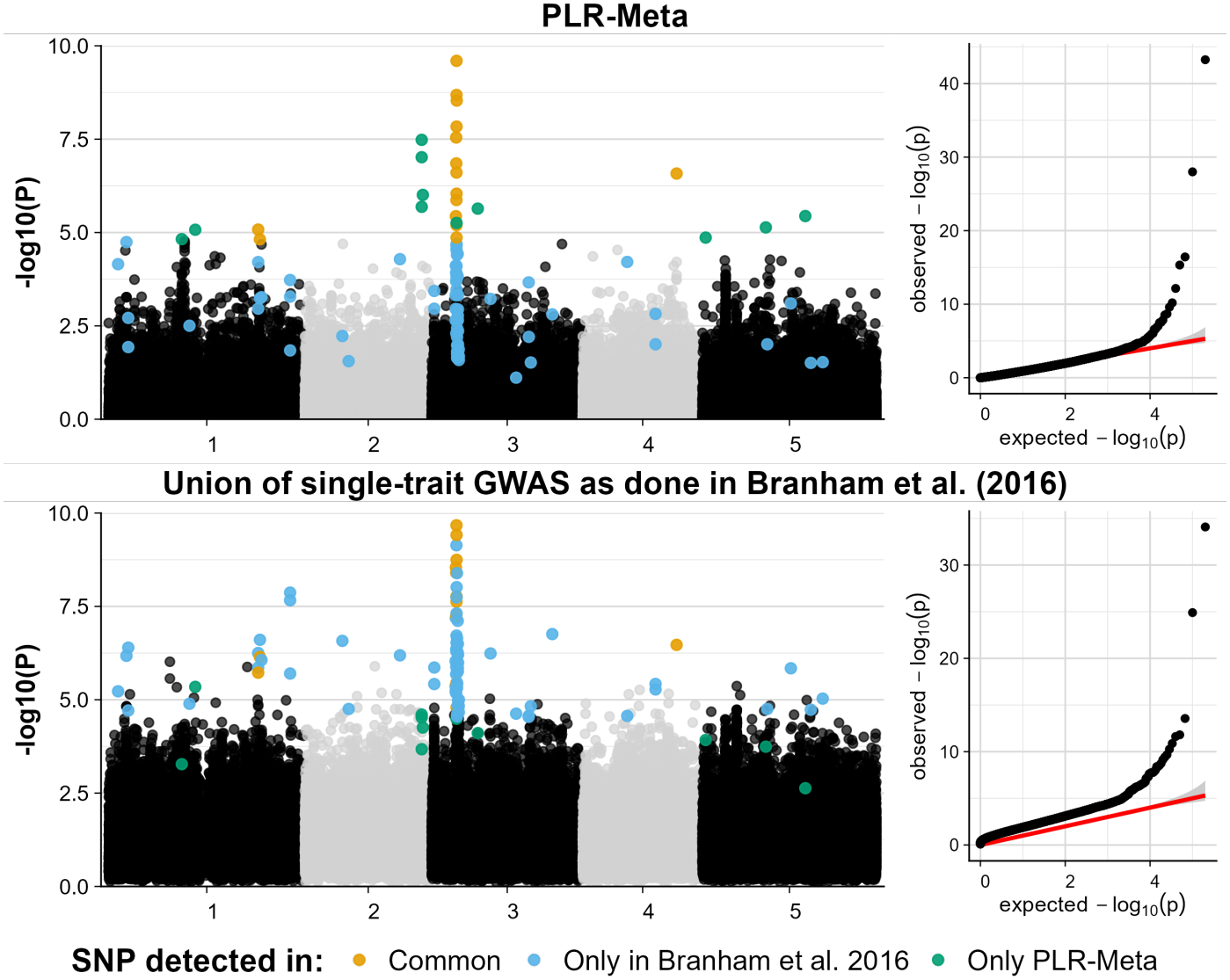
Manhattan plots and *p*-value qqplots of *A. thaliana* seed fatty acid composition obtained with the PLR-Meta pipeline (top row) or with the union of single trait GWAS (bottom row) as done in Branham et al (2016). For the union of single trait GWAS, multiple-testing corrections were applied within each of the nine single-trait GWAS separately, a SNP being declared significant when associated with at least one trait. For display purposes, each SNP is represented by its smallest p-value across the nine traits and only *−*log_10_(p) ranging from 0 to 10 are shown.

Figure 4 shows, for all pipelines, the FDR distributions at the Bonferroni threshold. As previously observed in figure 2, single-trait models induced FDR inflation in most settings, regardless of the transformation applied (Fig. 4; Supplementary figure 6). In contrast, reducing the dimension of the compositional dataset to *D −* 1 (*i*.*e*., applying the PLR or HS transformation) prior to meta-analysis reduced the FDR, keeping it close to the usual target level of 0.05 whatever the genotypic dataset, heritability level or genetic architecture (Fig. 4; Supplementary figure 6). Compared with the Prop-UST pipeline, this decrease was significant in all settings under the pleiotropic genetic architecture (Fig. 4) and in almost all settings under the one without pleiotropy (Supplementary figure 6). Multi-trait models also tended to reduce the FDR, but to a lesser extent and less consistently across settings. In particular, the HS-MT pipeline did not appear to reduce the FDR at moderate and high heritability levels (Fig. 4, *ϕ* = 60 and 100).

#### 3.1.3 Pleiotropy impacts QTN power detection

After Bonferroni correction and under the pleiotropic genetic architecture, power was on average higher for pleiotropic QTNs than for marginal ones in all settings (Supplementary figure 7). This power difference was significantly larger for pipelines combining a dimension-reducing transformation with a multi-trait approach (namely PLR-Meta, PLR-MT, HS-Meta and HS-MT), with median differences of about 0.10 against about 0.03 for the Prop-UST pipeline (Fig. 5). Exceptions were only observed at low heritability (*ϕ* = 20) where no pipeline differed significantly from Prop-UST for the *V. vinifera* dataset, i.e. in the setting with the lowest expected power, and where the difference was not significant for the PLR-MT pipeline with the *A. thaliana* dataset (Fig. 5). The prioritization achieved using PLR-Meta, PLR-MT, HS-Meta and HS-MT pipelines was due to a slight decrease of power observed for marginal QTNs in comparison with the FDR-inflated Prop-UST pipeline (Supplementary figure 7).

**Fig. 7.**
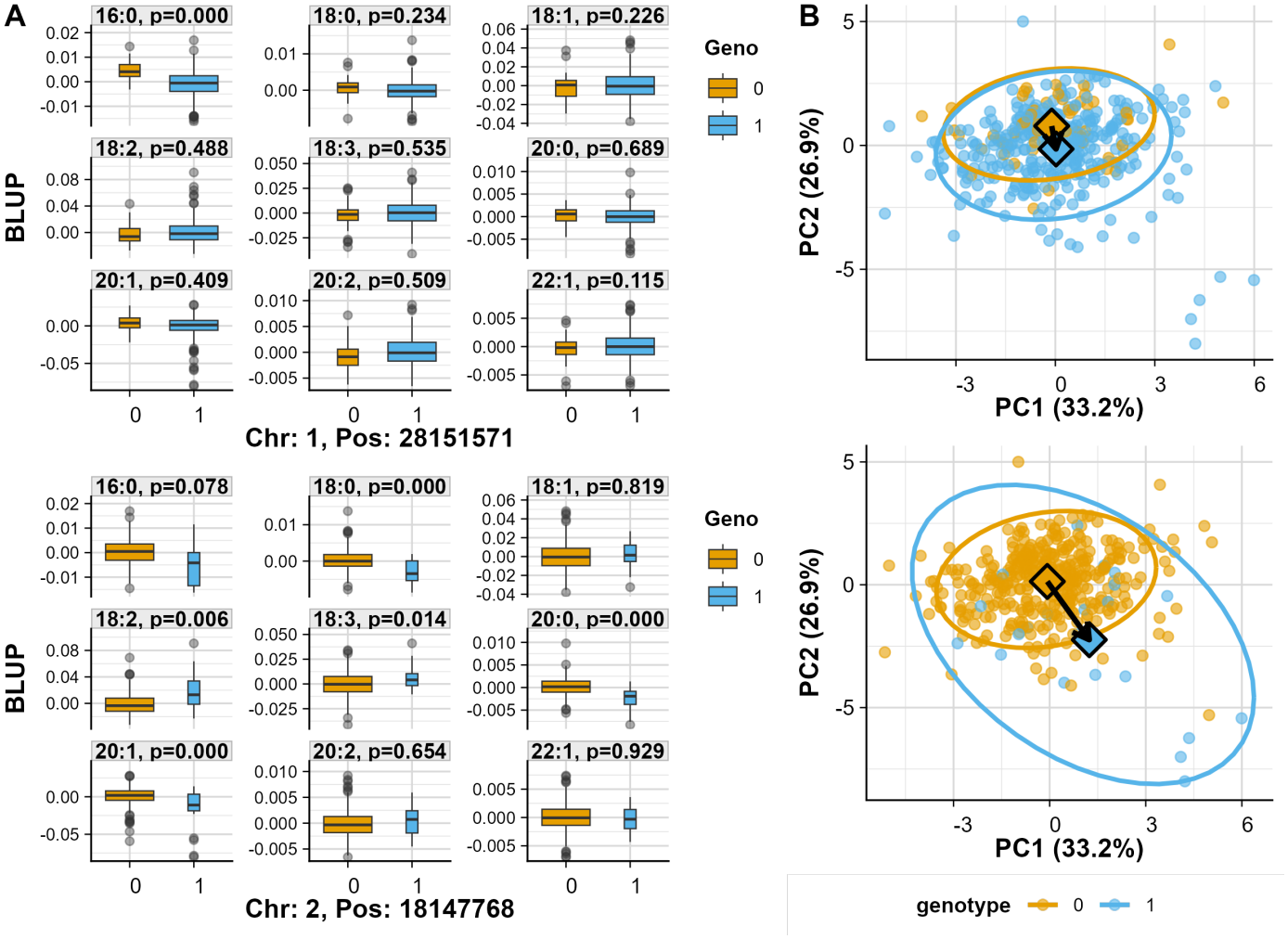
Effect comparison of the top SNPs from two pipeline specific regions. Top row: a SNP with a significant effect on *A. thaliana* fatty acid composition detected only by the union of single-trait GWAS applied in Branham et al (2016). Bottom row: a SNP detected only when GWAS are performed by using the PLR-Meta pipeline. For each SNP, genotypic effects on individual fatty acids are shown as boxplots (A) of genetic values (BLUPs), with the corresponding *p*-value indicated above each panel, while the effect on the whole composition is shown by a PCA of the nine genetic values (B). On the PCA, diamonds indicate the genotype centroids, ellipses give 95% confidence regions, and the arrow joins the two centroids. Genetic values were estimated one trait at a time using univariate linear mixed models accounting for kinship, and standardised before PCA.

### 3.2 Application to biological data

Simulation results showed the PLR-Meta pipeline to be the most effective at mitigating FDR inflation. Therefore, we applied this pipeline to investigate the genetic architecture of *A. thaliana* seed fatty acid composition and compared this pipeline to the trait-by-trait analysis employed by Branham et al (2016).

Although SNP detection had been performed trait-by-trait, the union of single-trait GWAS was summarised by selecting the smallest *p*-value for each SNP. That way, *p*-values under the null hypothesis were not uniformly distributed as illustrated by the corresponding qqplot in Figure 6. In contrast, PLR-Meta *p*-values appeared uniformly distributed under H0 on the qqplot (Fig. 6), but the histogram revealed deflation (Supplementary figure 8).

PLR-Meta yielded 32 SNPs significantly associated with the seed fatty-acid composition of *A. thaliana*. This number is lower than the 114 SNPs previously identified by Branham et al (2016). However, the significant SNPs identified here were not a subset of the previously detected SNPs, as 11 SNPs were new (SNPs that are specific to either the pipeline used in Branham et al, 2016 or the PLR-Meta pipeline are listed in Supplementary table 2). When considering the genomic regions corresponding to the significant SNPs, we identified eight new regions, while 26 regions previously detected in Branham et al (2016) were not significant with the PLR-Meta pipeline (Fig. 6). Most differences involved SNPs close to the significance threshold in both analysis pipelines. However, by grouping SNPs with overlapping windows into regions, we identified two regions containing several significant SNPs that were detected by a single pipeline, one specific to the pipeline of Branham et al (2016) and the other to the PLR-Meta pipeline (Fig. 6). The region specific to Branham et al (2016) was located on chromosome 1 at 28,141,571 - 28,164,412 bp and included three significant SNPs (top SNP *p*-value = 1.35 *×* 10^*−*8^). The top SNP of this region had a significant effect on the proportion of 16:0 only, while its effect on the global composition appeared to be low according to the first two components of a PCA performed on the standardized genetic values of the nine fatty acids (Fig. 7). The PLR-Meta specific region was located on chromosome 2 at 18,137,312 - 18,157,815 bp and also included three significant SNPs (top SNP *p*-value = 3.3 *×* 10^*−*8^). The effect of the top SNP of this region did not seem to be limited to one fatty acid only as shown by the boxplots on figure 7. Moreover, the associated raw marginal *p*-values were lower than 0.05 for 5 out of the 9 fatty acids. In accordance, there was a clear fatty acid composition variation between genotypes at this SNP as reported by the PCA (Fig. 7).

## 4 Discussion

### 4.1 Objectives and main findings

Compositional datasets are commonly encountered in quantitative phenotypes, yet their specific statistical properties are rarely explicitly accounted for in genome-wide association studies (Branham et al, 2016; Leamy et al, 2017; Carlson et al, 2019; Chen et al, 2021). In this study, we evaluated the impact of compositional data transformations and GWAS models on error rate and detection power when investigating the genetic architecture underlying compositional phenotypes. Using simulations based on two contrasting genotypic datasets (*A. thaliana* and *V. vinifera*) and a range of heritability levels and genetic architectures, we showed that (1) union of single-trait GWAS results, corresponding to the by-default procedure, systematically inflates the FDR regardless of the transformation applied, (2) dimension reduction of the compositional dataset prior to combination with multi-trait approaches can maintain a low FDR when associated with stringent thresholds, and (3) detection power increases for pleiotropic QTNs when applying this recommended stringent pipeline. Finally, the application of such a stringent pipeline to real fatty acid composition data in *A. thaliana* confirmed these findings and revealed new candidate genomic regions that had not been previously identified by standard single-trait analyses (Branham et al, 2016).

### 4.2 Union of single-trait GWAS on compositional data inflates the FDR

A common practice when analyzing compositional phenotypes in GWAS is to perform trait-by-trait analyses and report the union of significant SNPs across all traits (Branham et al, 2016; Leamy et al, 2017). As expected, our simulations demonstrate that this approach systematically inflates the FDR, regardless of the data transformation applied. The inflation can easily be explained by the inappropriate p-value correction commonly used. Indeed, the Bonferroni or BH corrections are applied marginally rather than globally, increasing the risk of type I errors through insufficient correction. This is consistent with the slight FDR reduction induced by dimension reducing transformations that decreased the number of marginal tests from *D × N*_*SNP*_ to (*D −* 1) *× N*_*SNP*_. The application of p-value corrections such as the BH correction to all pooled p-values may control the global FDR, but hierarchical testing procedures might further control the rate of false discoveries, increasing the reliability of the discovered associations as demonstrated in Peterson et al (2016). Overall, these observations suggest that single-trait GWAS models are not appropriate to investigate the genetic architecture of compositional traits.

### 4.3 Recommended pipeline: dimension reduction followed by meta-analysis

Our simulations showed that combining a dimension-reducing transformation (PLR or HS) with a multi-trait approach (meta-analysis or multi-trait model) reduced FDR inflation compared with the union of single-trait GWAS, except for the HS-MT pipeline, while preserving reasonable power whatever the genotypic dataset used. The advantages of multi-trait approaches over repeated univariate analyses in the presence of genetic covariance between traits have been demonstrated in a variety of contexts (Korte et al, 2012; Stephens, 2013; Clauw et al, 2025). Our results extend this finding to compositional data, provided that the dimension reduction step is applied first. To leverage these multi-trait advantages for compositional data, a fundamental principle reviewed in Filzmoser et al (2018) must be respected: a transformation producing *D −* 1 coordinates must be applied prior to the use of standard multivariate models (Aitchison, 1986; Filzmoser et al, 2018). The PLR and HS transformations remove the constant-sum constraint and yield *D −* 1 coordinates, making the variance–covariance matrix of the traits non-singular, which is a requirement for multi-trait models (Van den Boogaart and Tolosana-Delgado, 2013; Filzmoser et al, 2018). Conversely, the singular variance–covariance matrix of raw proportions and GPLR-transformed data not only prevents the use of multi-trait models, but also induces an FDR inflation of meta-analysis comparable to or worse than that observed with the union of single-trait GWAS. Therefore, applying dimension reduction prior to multi-trait or meta-analysis modelling is critical for GWAS of compositional data.

Of the two multi-trait approaches, the meta-analysis model of De Walsche et al (2025) reduced the FDR after dimension reduction more consistently across settings than the multi-trait model of Korte et al (2012). The inflated type I error rate observed for the HS-MT pipeline at moderate and high heritability levels may be related to the properties of the HS transformation which, although it removes the constant-sum constraint, expresses the data as bounded angles on the unit hypersphere rather than in the real space, making multi-trait modelling sometimes inappropriate (Martín-Fernández et al, 2011). Meta-analysis thus appeared less sensitive to the choice of dimension-reducing transformation, although PLR-Meta performed slightly better than HS-Meta. From a practical point of view, the PLR-Meta pipeline is particularly attractive as it is computationally efficient and builds on standard single-trait GWAS outputs. However, PLR, like all log-ratio transformations, cannot be applied when zero values are present (Filzmoser et al, 2018). In this case, the HS-Meta pipeline represents a viable alternative, at the price of a slightly lower performance and of involving a much less documented transformation (Wang et al, 2007; Martín-Fernández et al, 2011; Alenazi, 2023).

Although an appropriate pipeline clearly reduced FDR inflation after BH correction compared with single-trait approaches, it hardly decreased toward the targeted level, as a more stringent Bonferroni correction is required to reach 5% of false discoveries. This highlights the difficulty in controlling false positives when analyzing compositional data. The residual FDR inflation reported here increased with heritability, it might therefore be explained by SNPs located near major QTN windows and in low or moderate LD with the major QTN, which become detectable at high heritability and are in this case mis-classified as false positives. However, the FDR inflation was concomitant with an FPR inflation on the major-QTN-free chromosomes, which cannot be attributed solely to the mis-classification of out-of-window SNPs in LD with the major QTN. Another explanation might lie in the design of the generative model used here, as background SNPs could hypothetically become detectable at high heritability levels and thus mis-classified as FP. However, we also evaluated a scenario without genetic background and still observed such FDR inflation (not shown). It might instead be due to long-range and inter-chromosomal LD between major QTNs and non-causal SNPs, generating spurious associations at markers only distantly linked to the causal loci (Platt et al, 2010; Atwell et al, 2010). Increasing heritability increases each causal contribution and therefore the signal borrowed by these markers, this may explain the joint rise of the FDR on QTN-carrying chromosomes and the FPR on the major-QTN-free chromosomes. Finally, it is worth mentioning that this phenomenon is independent of the multi-trait framework, as it was also observed with single-trait analyses.

### 4.4 Pleiotropic prioritization

Compared with the union of single-trait GWAS results, the combination of a dimension-reducing transformation and a multi-trait approach increases the representation of pleiotropic QTNs among detected QTNs. This result could be expected from the design of multi-trait approaches, which have been developed to detect loci with correlated effects across phenotypes (Korte et al, 2012; De Walsche et al, 2025), and is consistent with the growing evidence that multi-trait approaches confer the greatest power gains precisely for pleiotropic variants (Korte et al, 2012; Stephens, 2013; Clauw et al, 2025). However, to the best of our knowledge, this result has not been reported in the context of compositional data so far. This prioritization of pleiotropic QTNs was less pronounced in low-power datasets (*V. vinifera*, small sample size), suggesting it may be less effective for poorly heritable traits or limited sample sizes. Compositional data analysed through GWAS may represent biological processes such as resource allocation to various plant organs or the relative proportions of molecules of interest (Branham et al, 2016; Carlson et al, 2019; Golan et al, 2024). Depending on the question, one may want to identify either loci influencing marginal values or pleiotropic loci influencing multiple parts simultaneously. In the latter case, the pleiotropic prioritization property of the recommended pipeline represents a clear advantage over single-trait analyses.

### 4.5 Application to real data supports simulation findings and reveals new candidates

Application of the PLR-Meta pipeline to the seed fatty acid composition of *A. thaliana* confirmed the patterns observed in simulations. Compared with the trait-by-trait analysis of Branham et al (2016), our pipeline identified fewer significant SNPs, consistent with its stringent FDR control. However, the detected SNPs were not a simple subset of those previously identified, and several new genomic regions were uncovered. Among the newly identified regions, those on chromosome 2 seem to be pleiotropic, with top SNPs affecting multiple fatty acid proportions simultaneously. This is consistent with our simulation results showing that pleiotropic QTNs are preferentially retained by multi-trait approaches, as already described for correlated phenotypes (Korte et al, 2012; Stephens, 2013; Clauw et al, 2025). Moreover, QTNs showing pleiotropic effects on fatty acids are expected given the shared biosynthetic pathways connecting these compounds (Li-Beisson et al, 2013). On the contrary, the chromosome 1 region detected only in Branham et al (2016) appeared to have a narrow, single-trait effect on the proportion of 16:0, and its non-detection here likely reflects the lower sensitivity of our pipeline for marginal QTNs, a necessary trade-off given the substantial improvement in FDR control demonstrated in simulations.

The lack of clear evaluation and demonstration of CoDA-based GWAS pipelines may have hindered their application in biological studies. Through thorough simulation-based performance evaluation, the present study paves the way toward a broader application of these approaches. Beyond the Branham et al (2016) study considered here, our pipeline could be of use to plant geneticists to investigate the genetic architecture of, among others, seed carbon/nitrogen/sulfur composition (Chen et al, 2021), organ ionome (Yang et al, 2018; Orasen et al, 2025), cell wall composition (Li et al, 2016; Dong et al, 2025), or even microbiome composition (Wallace et al, 2018). Beyond plant genetics, the recommended pipeline could be valuable in many animal genetics applications where the non transformed and trait-by-trait workflow was found to be applied, including lamb carcass composition (Matika et al, 2016), Angus beef cattle or pig fatty acid composition (Saatchi et al, 2013; Zhang et al, 2019), or milk composition in dairy goats (Huang et al, 2025) or cows (Sanchez et al, 2019).

## 5 Conclusion

In the present study, we aimed to identify a GWAS procedure to explore compositional trait architecture that reaches high quality standards by controlling for false positive inflation. To this end, we conducted a simulation-based evaluation of CoDA transformations combined with various GWAS models. Single-trait methods were shown to induce FDR inflation whatever the CoDA transformation applied. This inflation could be substantially alleviated by the use of a dimension-reducing CoDA transformation in combination with a multi-trait or meta-analysis model and a stringent multiple-testing correction procedure. Additionally, we showed that the recommended approach prioritized pleiotropic SNPs over marginal ones, a property that is of major interest when studying compositions with complex biosynthetic pathways.

Beyond the CoDA-based pipeline evaluated here and designed following the transform-then-model workflow, an alternative would be to model the compositional traits directly on the simplex using Dirichlet regression (Hijazi and Jernigan, 2009; Maier, 2014), to avoid interpretability issues associated with log-ratio transformations. However, the computational cost of Dirichlet regression remains, to our knowledge, prohibitive for running GWAS. It is a future work to investigate how such models could be used in post-GWAS analyses on significant SNPs only to further improve result interpretability.

## Data availability

Supplementary information, including figures, tables, scripts and codes are available at https://doi.org/10.57745/NCPXV7. Supplementary information are described in the https://doi.org/10.57745/2OWPPY. To ease the application of the pipeline recommended here to other data, a vignette is available at https://doi.org/10.57745/NCPXV7.

## Acknowledgements

We thank Laurent Torregrosa for administration of ANR G2WAS project. We acknowledge Meso@LR (Université de Montpellier) for providing the high-performance computing resources used in this study.

## Footnotes

1 Although the Bonferroni procedure aims at controlling the Family-Wise Error Rate, only FDR control performance are reported here.

